# Can Pooled SNP Representations Detectably Improve Drug Response Prediction Cancer Cell Lines?

**DOI:** 10.64898/2026.12.16.773405

**Authors:** Wei-Zhi Lin

## Abstract

Predicting drug response from SNPs and drug structure could serve compounds lacking pharmacogenomic evidence, but only if SNP features add information beyond tissue, drug and dose. We tested this in unseen cancer cell lines from the PRISM screen (346 lines, 10,409 compound-dose treatments), using cross-validation grouped by cell line and compound, and replicated it in independent GDSC lines. Over a tissue-only model, somatic driver mutations raised the control-drug correlation from 0.264-0.362, confirming sensitivity, whereas an SNP language-model embedding (0.012) and genotype principal components (−0.008) did not; GDSC agreed. Two evaluation designs manufactured an apparent signal: on lines seen in training, shuffled genotypes reproduced the genomic gain exactly (0.268 against 0.268), and a mean by drug and dose reached a pooled correlation of 0.877 without cell-line information. On GDSC, the same baseline accounted for 73% of the variance in the logarithm of IC50, close to the pooled figures published for genomic models of this kind. Pooled SNP encodings give no detectable gain beyond tissue; single-variant effects remain possible.

## 1. Introduction

The translation of genomic information into individualized therapeutic decisions remains incomplete. Genome-wide association studies (GWAS) and polygenic risk scores (PRS) have characterized the heritable architecture of many traits, yet their predictive performance is generally insufficient for clinical deployment, and large, ancestry-matched cohorts are required to overcome population heterogeneity. A central reason is methodological scope: GWAS and PRS estimate the additive effect of genetic variants on a phenotype, but drug response is jointly determined by the chemical identity of the compound, the tissue and physiological context, and non-genetic patient factors that these methods do not represent. Deep-learning models for drug-response prediction have advanced in parallel, yet the most accurate systems depend on multi-omics inputs: somatic mutation profiles, transcriptomes and proteomes. Such inputs are expensive to acquire, of uncertain quality, and frequently impossible to obtain in non-oncological or systemic diseases where lesion tissue cannot be sampled. This dependence confines multi-omics models largely to oncology and limits their scalability. SNP profiles offer an attractive alternative, since they are inexpensively and non-invasively obtained from peripheral blood, are stable across the lifespan, and have been shown to carry sufficient information to reconstruct genome-scale features. A model that predicts drug response primarily from SNP profiles and drug structure would, in principle, be applicable across disease areas and extensible to demographic and medical-record inputs.

Earlier studies have linked chemical structure to cellular response (1, 2) and have predicted drug sensitivity from multi-omics profiles, as in MOLI (3) and DeepFusionCDR (4). The two-stream design tested here, in which cell-line features and chemical descriptors of the drug enter a single model trained across all drugs, follows an earlier model of this kind (5). The pharmacogenomic literature maps individual variants or somatic lesions to drug-sensitivity phenotypes while treating the drug itself as a categorical label (6-9). Interpretable attention models expose which inputs drive predictions and, in recent architectures, attribute response to molecular subgraphs or active substructures, yet report that attribution at the pathway-by-subgraph or gene level rather than the functional-group-by-variant level (10, 11).

The study closest to this one combined inherited (germline) variants with somatic mutations in 993 cell lines and 265 drugs from the GDSC project (12). Adding germline variants significantly improved prediction for 12 of the 265 drugs, and nine drugs had a genome-wide significant germline association. The authors concluded that the germline contribution can be as large as, or larger than, that of somatic mutations. Their models selected individual variants. Whether pooled representations of the whole SNP profile, such as language-model embeddings, carry the same information in unseen cell lines is a separate question, and it is the one addressed here.

How such models are evaluated has come under scrutiny. An earlier study showed that common measures of response depend largely on the drug rather than on the cell line, which makes prediction appear easier than it is (13). The DrEval study reported that deep-learning models barely outperform a naive predictor built from mean drug and cell-line effects (14). A high overall correlation can therefore coexist with no ability to distinguish one cell line from another, which is the ability that personalized prediction requires.

This study asks one question: do SNP features improve drug-response prediction beyond tissue, drug and dose on cell lines the model has never seen? A negative answer is informative only if the same method can detect genetic effects that are already known. A positive control was therefore built into the design, and the analysis was repeated in an independent set of cell lines from a second drug screen.

## 2. Methods

### 2.1 Data

Responses came from the PRISM secondary screen (15), expressed as the log2 fold change in viability (LFC), where −1 corresponds to about 50% fewer viable cells than in the untreated control. The matrix contains 346 cell lines and 10,409 compound-dose treatments, with 7.6% of values missing, leaving about 3.33 million measurements. It covers 1,448 compound names. SNP-array genotypes for the same lines came from the COSMIC cell-line resource (16) and covered 884,147 SNPs. The arrays record both inherited variants and copy-number changes acquired by the tumour. Without matched normal DNA, the two cannot be separated, so the genotypes are neither purely germline nor purely somatic. Hotspot mutations, and damaging mutations in a fixed list of tumour-suppressor genes, came from DepMap Public 24Q4 (17), giving 601 features. Within each fold, only features present in at least five training lines were used.

### 2.2 Input processing

Genotypes were coded as 0, 1 or 2 from the copy numbers of both alleles. The number of B-allele copies alone (0 to 14 in these data) is not sufficient, because tumour copy-number changes alter it. In four lines sampled, reading every count above 1 as homozygous would have misclassified 0%, 3%, 73% and 78% of heterozygous sites.

Genotypes were encoded with BMFM-DNA-SNP from IBM Research (18), a 113-million-parameter DNA language model based on ModernBERT (19) and pre-trained on the human reference genome with dbSNP variants incorporated (Hugging Face checkpoint ibm-research/biomed.dna.snp.modernbert.113m.v1, used with the tokenizer released with it). It reads DNA sequence as text and was trained to predict hidden pieces of the human reference genome (GRCh38), with known variants from dbSNP written in. A site with two possible alleles gets its own symbol, so the model sees variation as well as the reference sequence. A 768-dimensional embedding was produced to represent the SNP profile of each cell line. The genotype file for one line (NUGC4) lacks 11% of its probes in the source archive. These were treated as missing.

For the SNP embedding, the alleles of each line were joined in array order. A homozygous site was written as its allele and a heterozygous site as the single symbol that the model uses for that pair of alleles in its training data; missing sites were written as “N”. The sequence was divided into segments of 512 sites, which were tokenized with the checkpoint’s own tokenizer, and the model outputs were averaged within and then across segments. Two other ways of writing heterozygous sites were compared in an exploratory analysis.

Drug structures were encoded with MoLFormer-XL, also from IBM Research (20), a 47-million-parameter Transformer pre-trained on SMILES strings from PubChem and ZINC (Hugging Face checkpoint ibm-research/MoLFormer-XL-both-10pct); it reads a molecule’s structure as a line of text (SMILES) to predict hidden parts of that text. Its 768-dimensional embedding represents compound structure. Dosage was supplied as a separate input, encoded as log10 concentration with radial basis functions.

### 2.3 Model training and implementation

#### 2.3.1 Model implementation

Three families of models were compared. The mean baselines predicted the average training response overall, by dose, by drug, or by drug and dose. For ridge regression, the mean response for each drug and dose was first estimated from the training lines, and kernel ridge regression then predicted how each cell line departs from that mean; genomic features were added to the tissue kernel, so that each model is directly comparable with its tissue-only counterpart. Penalties were tuned separately for each compound, with “no cell-line effect” as an option, and for unseen compounds the mean response was predicted from chemical similarity (Morgan fingerprints) and dose. The neural model represented drug, tissue, dose and, where present, genomic features as separate tokens, which a two-layer, eight-head Transformer encoder combined (Figure 1). Drug structure was encoded with MoLFormer-XL (20), and the tokens were joined rather than averaged before the output layer. Seven versions were each trained on five folds with three random seeds (105 runs): one for every feature set in Table 1 except ploidy, and one trained on shuffled genotypes for each of the two primary SNP sets and for mutations.

**Table 1.** Cell-line feature sets. All models also receive tissue type.

| ***Feature set*** | ***Description*** | ***Role*** |
|---|---|---|
| Tissue |  | Reference |
| SNP embedding | 768 dimensions; heterozygous sites written with the model's two-allele symbols | Primary |
| Genotype principal components | 50 components fitted on training lines only | Primary |
| Mutations | DepMap hotspot and damaging mutations | Positive control |
| Ploidy | Mean and variability of copy number, and heterozygosity | Secondary control, ridge only |

**Figure 1.**
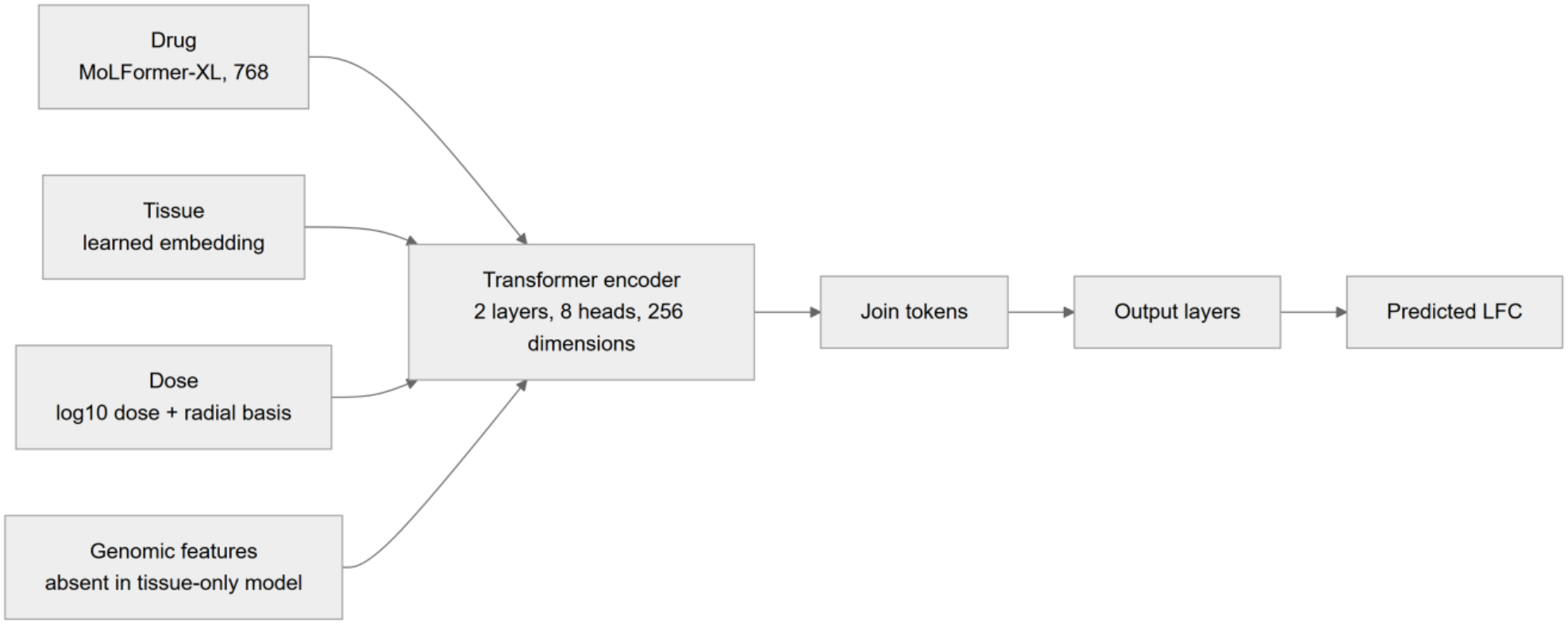
Neural model. Each input becomes a 256-dimensional token. The tissue-only version has no genomic token.

#### 2.3.2 Data splitting and training

Cell lines and compounds were each divided into five folds (Figure 2). In each round, one fold was used for testing, the next for validation and the remaining three for training (207 or 208 training lines), so that every line and compound was tested once. All doses, salts, stereoisomers and repeat screens of a compound were kept in the same fold, and no two cell lines appeared to come from the same donor (highest genotype correlation 0.31). Four test settings were scored. The warm setting comprised new pairs of known lines and known compounds: within the training lines and compounds, 5% of line-compound pairs were held out for testing and another 5% for validation, with all doses of a pair kept together. The cold-cell setting comprised unseen lines with known compounds and is the setting for the main question; the cold-drug setting comprised known lines with unseen compounds; and the cold-cold setting comprised unseen lines with unseen compounds. Model settings were chosen on validation data only, separately for each test setting in the neural model, and test data were scored once.

**Figure 2.**
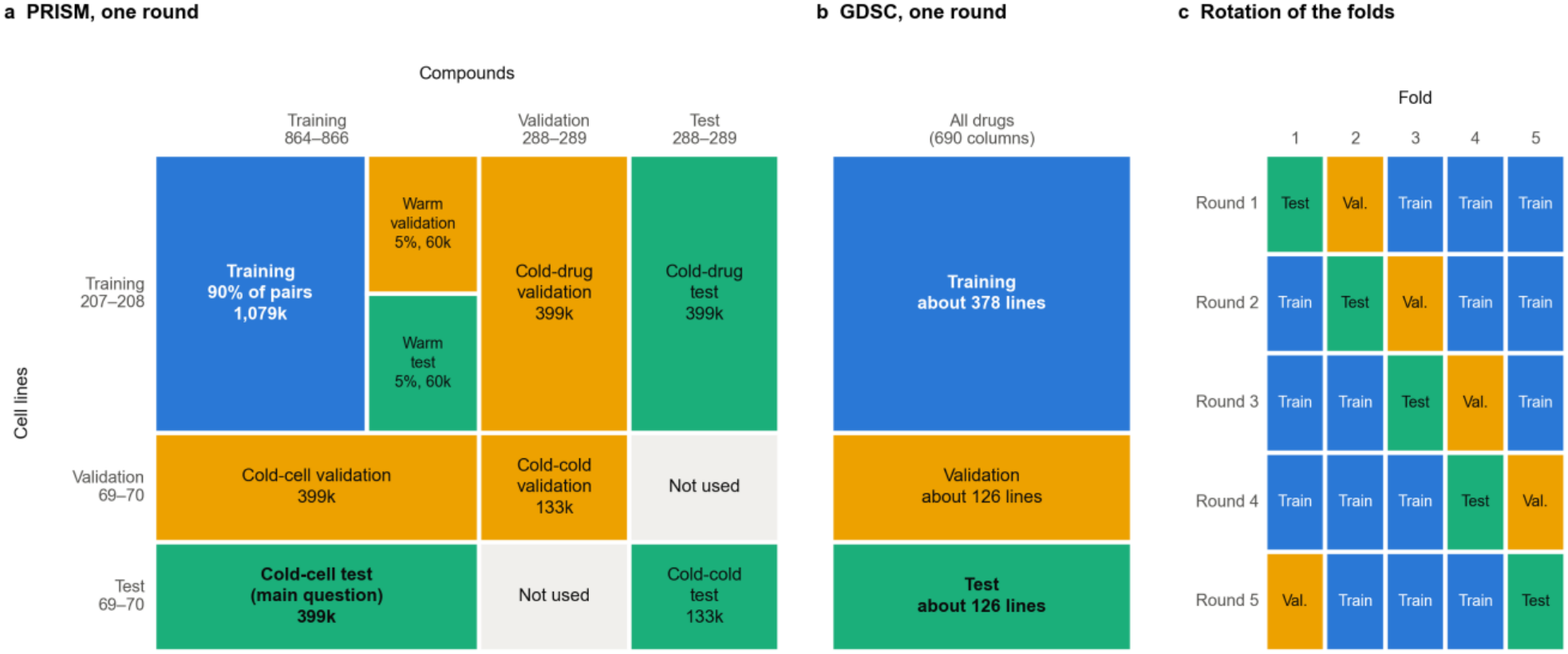
Training, validation and test sets. (a) One round of the PRISM analysis. Rows are cell lines and columns are compounds, where all doses, salts, stereoisomers and repeat screens of a compound count as one. Each block gives the mean number of measurements per round in thousands (k), excluding missing values. Blocks marked “Not used” combine validation lines with test compounds, or the reverse. (b) One round of the primary GDSC analysis, in which only the cell lines were divided. (c) Roles of the five folds in each round. In PRISM, the folds of lines and compounds rotate together. In GDSC, the five rounds were repeated with five random partitions of the lines. Block sizes are not exactly to scale.

#### 2.3.3 Outcome measures

Two primary outcome measures were used. The all-drug correlation was calculated for each compound and dose as the correlation between predicted and observed response across cell lines, and was then averaged over treatments; a model that predicts the same value for every line scores 0. The control-drug correlation applied the same measure to 14 drugs with a known genetic determinant at doses of 0.5 µM or above: BRAF and MEK inhibitors (dabrafenib, vemurafenib, PLX-4720, AZ-628, trametinib, selumetinib, cobimetinib, PD-0325901), MDM2 inhibitors (idasanutlin, AMG-232, nutlin-3) and PI3K inhibitors (alpelisib, taselisib, GDC-0941). Root-mean-square error (RMSE) and the pooled correlation over all measurements were reported as secondary measures.

#### 2.3.4 Tests and decision rule

Genotypes were shuffled within tissue, which preserves tissue information while breaking the link between a line and its own genotype; ridge models were refitted on 200 shuffled data sets, and the neural models were retrained on shuffled genotypes. A feature set was judged to carry signal only if three conditions held on cold-cell data. First, it gained at least 0.02 in all-drug correlation, or 0.05 in control-drug correlation, over the tissue-only model. Second, its Holm-adjusted p-value was below 0.05, using the corrected t-test of Nadeau and Bengio (21), which allows for training data shared between folds; the adjustment covered the two primary SNP sets and mutations on both measures, separately for ridge and neural models. Third, it outperformed the within-tissue shuffle (p < 0.05). A negative SNP result was considered interpretable only if mutations passed on the control drugs.

### 2.4 Disclosures

#### 2.4.1 Earlier analysis

An earlier analysis of the PRISM data in this project used a different neural model, without dose as an input, and a weaker evaluation: lines were held out but compounds were not, and tissue was shuffled together with genotype. Problems found in that analysis led to the present design. Preliminary results of that analysis were presented as a poster in 2026, without an abstract published online. The present paper supersedes the poster, and none of those results are used here.

#### 2.4.2 Timing of the rule

The rule was set before the full run, but after small test runs of the ridge models and short neural runs on two folds. Per-compound tuning, the scaling of mutation features and the control-drug measure were added because the first ridge version missed known BRAF and TP53 effects. The rule was not registered externally.

#### 2.4.3 Partial reruns

Two errors affected only the SNP embedding, and each was followed by a partial rerun. In the first full run, a software incompatibility caused the tokenizer to convert every sequence segment into one unknown token, so the SNP embedding was identical for all lines. This was found because real and shuffled genotypes gave identical results. After that fix, a further check found that the embedding still used the tokenizer supplied with the model’s software library rather than the one released with the checkpoint. Only 24 of the 4,096 token identifiers agreed, and on the human reference genome the model’s loss in predicting hidden tokens was at chance level with the library tokenizer (8.31) and well below it with its own (5.23). The embedding was therefore recomputed with the checkpoint’s own tokenizer, and the ridge models in both screens and the 30 neural runs that use the embedding were repeated. All other results, including the GDSC replication, had been seen by then, but the rule, folds, seeds and model settings were not changed. The unaffected baselines were reproduced exactly, and a repeated neural run matched the saved one. No version of the SNP embedding met the decision rule. All SNP-embedding results reported here use the corrected embedding.

### 2.5 Replication

#### 2.5.1 Purpose

The ridge analysis was repeated in a second drug screen. The plan was fixed after the PRISM results were known but before any real GDSC result was seen; the code was tested only on scrambled GDSC responses with planted effects. The plan was not registered externally.

#### 2.5.2 Data

Responses were the published areas under the dose-response curve (AUROC) from GDSC release 8.5 (October 2023) (16, 21). Higher values mean greater resistance. Each drug in each of the two screens (GDSC1 and GDSC2) formed one column, and columns with fewer than 100 lines were excluded. Genotypes and mutations came from the same sources, DepMap.

### 2.5.3 Cell lines

The primary analysis used the 630 GDSC lines that were not among the 346 PRISM lines and shared no donor with them (537 drugs in 690 columns). The secondary analysis used all 971 lines with genotype and lineage, of which 341 were also in PRISM.

#### 2.5.4 Analysis

The feature sets, ridge method, within-tissue shuffle (200 refits) and decision rule, with four differences. First, only ridge regression was used, because the neural model had failed its positive control in PRISM. Second, the control drugs were the 10 of the 14 that GDSC also tested (21 columns): dabrafenib, PLX-4720, AZ628, trametinib, selumetinib, PD0325901, nutlin-3a, alpelisib, taselisib and pictilisib (GDC-0941). Third, because AUROC summarizes all doses, correlations were calculated within each drug and screen rather than within each drug and dose. Fourth, five-fold cross-validation was repeated with five random partitions (25 folds). In simulations on scrambled responses with a true gain of about 0.10, one partition met the size and significance criteria in 43% of runs and five partitions in all 40 runs; with a gain of about 0.06, five partitions met them in 60% of runs.

#### 2.5.5 Known SNP effect

As a check outside the decision rule, rs1800566 in *NQO1* was tested against response to 17-AAG (tanespimycin), the strongest association reported by Menden et al. (12). AUROC was regressed on the number of loss-of-function alleles, adjusted for tissue, with a two-sided test.

### 2.6 Post hoc robustness checks and alternative explanations for the SNP result

The following analyses were designed after the PRISM and GDSC results above were known. They are reported next to the main results, which they do not change, and use the same ridge code, measures and thresholds.

#### 2.6.1 Further PRISM partitions

The PRISM results depend on one random division of lines and compounds into five folds. The ridge analysis was repeated with four further divisions (random seeds 2027 to 2030), which with the original give 25 folds, as in GDSC. The SNP embedding, genotype principal components, mutations and ploidy were tested with 200 within-tissue shuffles per division, the same decision rule and the same Holm adjustment.

#### 2.6.2 Individual SNPs

To test whether selected variants help where pooled features did not, a ridge model was given individual SNPs chosen separately for each compound. Within each fold, and using the training lines only, SNPs with a call rate of at least 95% and a minor allele frequency of at least 5% were kept (∼ 715,000), responses and genotypes were adjusted for tissue, and the 300 SNPs most correlated with the response to each compound were retained. A kernel built from the top 10, 30, 100 or 300 of these was added to the tissue kernel. The number of SNPs, their weight and the penalty were chosen for each compound on the validation lines, with “no cell-line effect” as an option. The model was compared with the tissue-only ridge model in PRISM and in the 630 independent GDSC lines (25 folds) on the two main measures, with the Holm adjustment over both. As a check, the rank of rs1800566 among the SNPs selected for 17-AAG and the gain in correlation for 17-AAG were recorded. The shuffle test was to be run only if the size and significance criteria were met, because it cannot reverse a negative verdict.

#### 2.6.3 *NQO1* in PRISM

The test of rs1800566 against 17-AAG described above was repeated with the PRISM responses to tanespimycin. LFC was regressed on the number of loss-of-function alleles, adjusted for tissue, separately at each dose. Because a lower LFC means more killing, resistance gives a positive effect. The 2.5 µM dose, used for Table 2, was named in advance as the primary dose. As 341 of the 346 PRISM lines are also GDSC lines, this test concerns the assay rather than new cell lines.

**Table 2.** Known mutation-drug associations at 2.5 µM. The effect is the difference in LFC between mutant and wild-type lines, adjusted for each line’s general sensitivity. Negative values mean greater sensitivity. Tests are one-sided and unadjusted.

| ***Mutation*** | ***Drug class*** | ***Drugs tested*** | ***Range of effects (LFC)*** | ***Drugs with p < 0.05*** |
|---|---|---|---|---|
| BRAF hotspot | BRAF and MEK inhibitors | 8 | −1.26 to −0.50 | 8 |
| PIK3CA hotspot | PI3K inhibitors | 3 | −1.24 to −0.53 | 3 |
| TP53 hotspot | MDM2 inhibitors | 3 | +0.53 to +1.50 | 3 |
| TP53 damaging | MDM2 inhibitors | 3 | +0.85 to +2.26 | 3 |
| KRAS hotspot | EGFR inhibitors | 4 | −0.01 to +0.18 | 1 |

#### 2.6.4 Chemistry and the SNP gain

The embedding could add nothing on average and still help for one class of compound. Two tests were specified for this, both before any output was read. The first screened the 63 functional groups listed in data/functional_groups.json, matched by SMARTS pattern. For each group, the gain of the tissue-plus-embedding model over the tissue-only model was computed for every compound on unseen lines, and the mean gain of the compounds carrying the group was contrasted with that of the rest; a group needed at least 15 compounds on each side. Significance required both a permutation of compound labels within strata of potency and molecular size (5,000 draws) and replication across the five folds by the corrected t-test, the larger p-value counting, with a Benjamini-Hochberg adjustment over the groups tested. The second test named one class in advance on mechanistic grounds: *NQO1* is the two-electron quinone reductase that activates 17-AAG inside the cell, and rs1800566 is loss of function, so the loss-of-function allele should confer resistance to quinones as a class and not to 17-AAG alone. Quinones were matched by the 1,4-quinone pattern, which selects 16 of the 1,442 compounds. The effect per allele was estimated for each treatment as above and contrasted between quinones and the remaining compounds with the same stratified permutation. Because 17-AAG and its analogue are the compounds the hypothesis came from, and because six of the quinones are anthracyclines, whose accepted primary target is topoisomerase II rather than quinone activation, the contrast is also reported with those compounds removed. Predictions were not attributed to functional groups, because no neural model passed the decision rule and the attention weights of a model without detectable signal would rank noise.

#### 2.6.5 Mean baseline in GDSC

The minimum baseline was also computed on the GDSC response, whose published measure has no dose axis. Each held-out value of the natural logarithm of IC50 in release 8.5 was predicted by the mean of its own drug and screen, estimated from the training rows only, so the model used no information about the cell line. Eight-fold cross-validation was applied twice, once over individual values and once grouped by cell line, with three fold seeds. The analysis uses the published responses alone and none of the features or folds of the analyses above.

## 3. Results

### 3.1 The data contain known genetic effects

Expected mutation-drug associations were clear (Table 2). Lines with BRAF mutations were more sensitive to all eight BRAF and MEK inhibitors tested, PIK3CA-mutant lines were more sensitive to all three PI3K inhibitors, and TP53-mutant lines were more resistant to all three MDM2 inhibitors. KRAS mutations had little or no effect on response to EGFR inhibitors. These results indicate that cell lines, genotypes and responses are correctly matched.

### 3.2 SNP features give no detectable gain on unseen cell lines

On the control drugs, adding mutations to ridge regression raised the correlation from 0.264 to 0.362, with a gain in every fold (0.082 to 0.148). This met all three conditions. Neither SNP feature set did (Table 3, Figure 3). The secondary set, ploidy, which was outside the formal rule, also showed no clear gain with ridge on the control drugs: +0.026 (−0.039 to 0.090). With the neural model, the SNP embedding lowered the control-drug correlation relative to the tissue-only version (Holm p = 0.042). This does not affect the rule, which counts only gains. Under the decision rule, the result is that SNP features add nothing detectable, although known mutation signal was detected.

**Table 3.** Gain over the tissue-only model on unseen cell lines, with 95% confidence intervals. The required gain is 0.05 for control drugs and 0.02 for all drugs.

| ***Model*** | ***Feature set*** | ***Control drugs: gain (95% CI)*** | ***Holm p*** | ***Shuffle p*** | ***All drugs: gain (95% CI)*** | ***Holm p*** | ***Shuffle p*** | ***Passes*** |
|---|---|---|---|---|---|---|---|---|
| Ridge | Mutations | +0.099<br>(0.043 to 0.155) | 0.048 | 0.005 | +0.002<br>(−0.003 to 0.007) | 0.583 | 0.045 | Yes |
| Ridge | SNP embedding | +0.012<br>(−0.046 to 0.071) | 0.587 | 0.005 | −0.004<br>(−0.009 to 0.002) | 0.401 | 0.274 | No |
| Ridge | Genotype principal components | −0.008<br>(−0.019 to 0.002) | 0.360 | 0.577 | −0.002<br>(−0.003 to −0.001) | 0.082 | 0.597 | No |
| Neural | Mutations | +0.031<br>(−0.106 to 0.169) | 1.000 | 0.138 | −0.024<br>(−0.055 to 0.008) | 0.433 | 0.235 | No |
| Neural | SNP embedding | −0.062<br>(−0.096 to −0.028) | 0.042 | 0.116 | −0.028<br>(−0.071 to 0.014) | 0.433 | 0.359 | No |
| Neural | Genotype principal components | −0.078<br>(−0.129 to −0.026) | 0.069 | 0.801 | −0.005<br>(−0.027 to 0.016) | 1.000 | 0.528 | No |

**Figure 3.**
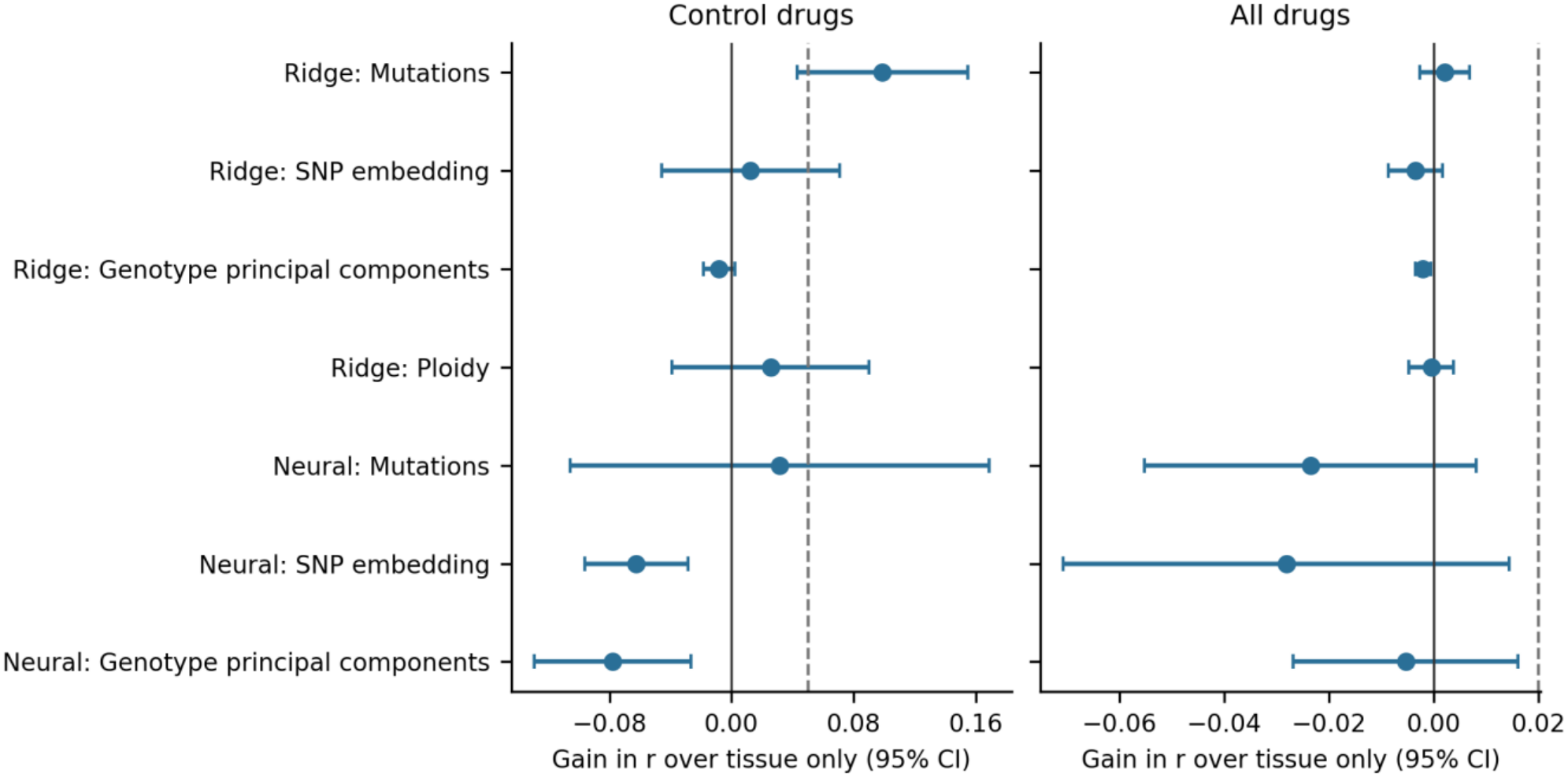
Gain over the tissue-only model on unseen cell lines. Points are mean gains over five folds and bars are 95% confidence intervals. Dashed lines mark the gain required by the decision rule.

### 3.3 The SNP embedding mainly reflects heterozygosity

With ridge regression on the control drugs, the SNP embedding did better than shuffled genotypes (p = 0.005), although its gain over tissue was small and uncertain. Ploidy showed the same pattern (p = 0.005). An exploratory analysis performed after the main results offers a likely explanation. Heterozygosity, the proportion of heterozygous sites in a line, accounts for 85% of the variance in the standardized embedding. The first principal component holds 86% of that variance, and heterozygosity explains 99% of the variation in this component. A heterozygous site is written with a different symbol from a homozygous one, so the averaged embedding largely measures how many such sites a line has. In cancer cell lines, this proportion is affected by loss of heterozygosity and other copy-number changes. The embedding therefore appears to summarize a genome-wide property of the tumour rather than specific variants. Adding the embedding to a ridge model that already contained tissue and heterozygosity changed the correlation by −0.002 across all drugs and by +0.002 on the control drugs. In the independent GDSC lines, heterozygosity also accounted for 85% of the variance, and the corresponding changes were −0.007 and +0.001.

Two other ways of writing heterozygous sites were compared in the same exploratory analysis, with the same folds and tests: as “N”, and as one of the two alleles chosen at random, so that nothing marks the site. Heterozygosity accounted for 84% of the variance of the embedding with “N” and for 0.4% with a random allele. None of the three encodings met the decision rule. On the control drugs, the gains over tissue were +0.012 (−0.046 to 0.071) with the model’s own symbols, +0.014 (−0.044 to 0.072) with “N” and −0.013 (−0.063 to 0.038) with a random allele; across all drugs, they were −0.004 in each case. Only the two encodings that mark heterozygous sites outperformed shuffled genotypes on the control drugs (p = 0.005 for both, compared with p = 0.52 for a random allele), which supports the view that this advantage comes from heterozygosity.

### 3.4 The neural model does not improve on simple baselines

On unseen lines, no neural model had a lower error than the average response for each drug and dose (Table 4). The pooled correlation was 0.86 to 0.88 for every model shown, including that average, which cannot distinguish between cell lines. Pooled correlation is therefore not evidence of personalized prediction. The all-drug correlation was below 0.04 for every model. For most compounds in this screen, differences between unseen cell lines could not be predicted from any of these inputs.

**Table 4.**
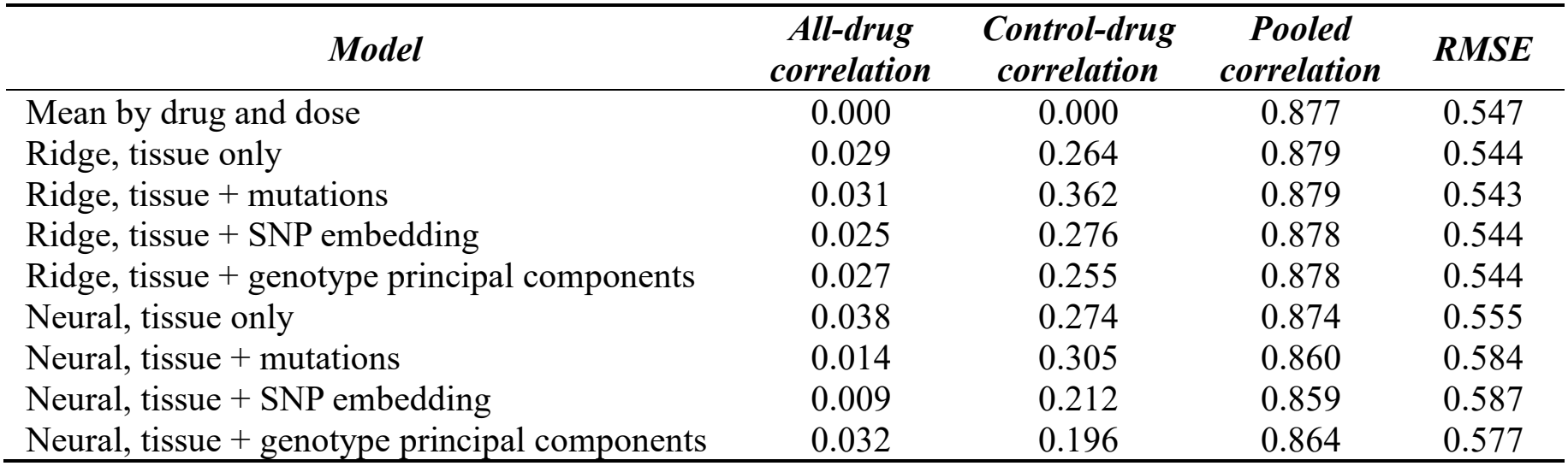
Performance on unseen cell lines. Values are means over five folds. Neural results are averaged over three seeds.

| ***Model*** | ***All-drug correlation*** | ***Control-drug correlation*** | ***Pooled correlation*** | ***RMSE*** |
|---|---|---|---|---|
| Mean by drug and dose | 0.000 | 0.000 | 0.877 | 0.547 |
| Ridge, tissue only | 0.029 | 0.264 | 0.879 | 0.544 |
| Ridge, tissue + mutations | 0.031 | 0.362 | 0.879 | 0.543 |
| Ridge, tissue + SNP embedding | 0.025 | 0.276 | 0.878 | 0.544 |
| Ridge, tissue + genotype principal components | 0.027 | 0.255 | 0.878 | 0.544 |
| Neural, tissue only | 0.038 | 0.274 | 0.874 | 0.555 |
| Neural, tissue + mutations | 0.014 | 0.305 | 0.860 | 0.584 |
| Neural, tissue + SNP embedding | 0.009 | 0.212 | 0.859 | 0.587 |
| Neural, tissue + genotype principal components | 0.032 | 0.196 | 0.864 | 0.577 |

### 3.5 On known cell lines, genomic features act mainly as an identifier

When the test lines had already been seen in training, genomic features appeared useful. In the warm setting, the all-drug correlation rose from 0.077 for the tissue-only neural model to 0.268 with the SNP embedding. The same model trained on shuffled genotypes reached 0.268 (Table 5). Cold-drug results, which also use known lines, showed the same pattern.

**Table 5.** All-drug correlation of the neural model with real and shuffled genotypes.

| ***Setting*** | ***Cell lines*** | ***Tissue only*** | ***SNP embedding, real*** | ***SNP embedding, shuffled*** | ***Mutations, real*** | ***Mutations, shuffled*** |
|---|---|---|---|---|---|---|
| Warm | Known | 0.077 | 0.268 | 0.268 | 0.250 | 0.244 |
| Cold-drug | Known | 0.064 | 0.179 | 0.174 | 0.193 | 0.194 |
| Cold-cell | Unseen | 0.038 | 0.009 | 0.020 | 0.014 | 0.026 |

The natural explanation is that a genomic vector works as a label that lets the model recognize a line and recall its general sensitivity. A shuffled vector serves this purpose equally well, and the advantage disappears on unseen lines. An evaluation on known lines alone would have suggested a genomic signal that does not generalize.

### 3.6 Prediction for unseen compounds is limited

For unseen compounds, ridge regression on chemical structure and dose had an RMSE of 0.961, compared with 1.026 for the average at each dose. Adding what was known about each cell line lowered it to 0.945. The neural models ranged from 1.006 to 1.014. When both line and compound were unseen, the all-drug correlation was below 0.02 for every model, and no feature set met the criteria that were applied to cold-cell data. These data therefore do not support accurate prediction for new compounds.

### 3.7 The result is replicated in independent cell lines

In the 630 GDSC lines that were not in PRISM, the outcome was the same (Table 6, Figure 4). Mutations raised the control-drug correlation from 0.411 to 0.491, with a gain in all 25 folds, and met all three conditions. Neither SNP feature set did.

**Table 6.** Gain over the tissue-only ridge model in 630 independent GDSC lines, with 95% confidence intervals. The required gain is 0.05 for control drugs and 0.02 for all drugs. Ploidy was outside the formal rule, so it has no Holm-adjusted p-value.

| ***Feature set*** | ***Control drugs: gain (95% CI)*** | ***Holm p*** | ***Shuffle p*** | ***All drugs: gain (95% CI)*** | ***Holm p*** | ***Shuffle p*** | ***Passes*** |
|---|---|---|---|---|---|---|---|
| Mutations | +0.080 (0.044 to 0.116) | <0.001 | 0.005 | +0.005 (−0.002 to 0.012) | 0.478 | 0.005 | Yes† |
| SNP embedding | +0.009 (−0.001 to 0.020) | 0.348 | 0.005 | −0.004 (−0.011 to 0.002) | 0.478 | 0.005 | No |
| Genotype principal components | −0.003 (−0.011 to 0.004) | 0.478 | 0.005 | −0.005 (−0.008 to −0.001) | 0.062 | 0.005 | No |
| Ploidy | +0.009 (−0.003 to 0.020) | n/a | 0.005 | +0.001 (−0.006 to 0.009) | n/a | 0.005 | n/a |

†: control drugs

**Figure 4.**
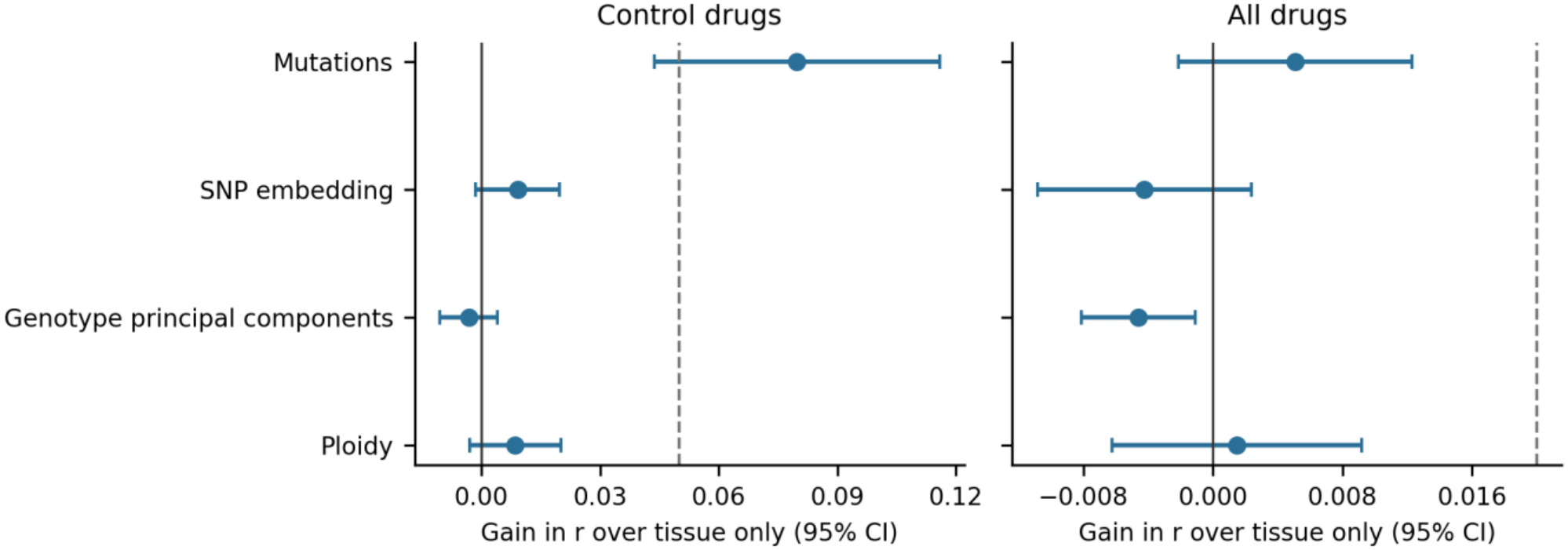
Gain over the tissue-only ridge model in 630 independent GDSC lines. Points are mean gains over 25 folds and bars are 95% confidence intervals. Dashed lines mark the gain required by the decision rule.

The confidence intervals for both SNP feature sets lay entirely below the required gain on both measures. For the SNP embedding on the control drugs, the upper limit was 0.020, compared with 0.071 in PRISM.

All feature sets did better than their shuffled versions (p = 0.005), including the SNP sets that gave no gain. Shuffled features lowered the correlation by about 0.01 relative to tissue alone, so a feature set could outperform the shuffle without improving on tissue. The real genotypes therefore carry some information that the shuffled ones do not, but too little to improve prediction beyond tissue.

The secondary analysis of all 971 lines gave the same verdict. On the control drugs, the gain was +0.079 (0.048 to 0.110) for mutations, +0.007 (−0.006 to 0.020) for the SNP embedding and −0.003 (−0.008 - 0.001) for genotype principal components. Across all drugs, mutations gained +0.008 (0.002 to 0.013, Holm p = 0.025), which is below the required 0.02.

### 3.8 A known single-SNP effect is present in the same genotypes

The loss-of-function allele of rs1800566 in *NQO1* was associated with resistance to 17-AAG in the 630 independent lines, in the expected direction and in both GDSC screens. The effect per allele in GDSC1 is +0.062 (95% CI = 0.044 to 0.081, p = 8.9 × 10^−11^); that in GDSC2 is +0.031 (95% CI = 0.018 to 0.044, p = 3.2 × 10^−6^). The effect is the increase in AUROC for each loss-of-function allele, adjusted for tissue. Tests are two-sided and unadjusted. This indicates that the genotypes can show an established SNP effect. It is not an independent discovery, because Menden et al. reported the association in GDSC.

### 3.9 Exploratory analyses

#### 3.9.1 Further PRISM partitions

Across the 25 folds from five divisions of the PRISM data, no SNP feature set met the decision rule, and mutations again met all three conditions on the control drugs (Table 7). For the SNP embedding on the control drugs, the gain was +0.012 (−0.023 to 0.047), and the upper limit was lower than with the original division alone (0.071). The gain in each division ranged from −0.002 to +0.021, so the original division (+0.012) was typical. Mutations gained 0.089 to 0.121 on the control drugs in every division. As in the original analysis, the SNP embedding and ploidy outperformed shuffled genotypes on the control drugs (p = 0.005) without a clear gain over tissue.

**Table 7.** Gain over the tissue-only ridge model on unseen PRISM lines, over five divisions into folds (25 folds; exploratory), with 95% confidence intervals. The first division is that of Table 3. Ploidy was outside the formal rule, so it has no Holm-adjusted p-value.

| ***Feature set*** | ***Control drugs: gain (95% CI)*** | ***Holm p*** | ***Shuffle p*** | ***All drugs: gain (95% CI)*** | ***Holm p*** | ***Shuffle p*** | ***Passes*** |
|---|---|---|---|---|---|---|---|
| Mutations | +0.106 (0.068 to 0.144) | <0.001 | 0.005 | +0.002 (−0.001 to 0.005) | 0.518 | 0.050 | Yes† |
| SNP embedding | +0.012 (−0.023 to 0.047) | 0.529 | 0.005 | −0.002 (−0.005 to 0.001) | 0.497 | 0.114 | No |
| Genotype principal components | −0.005 (−0.015 to 0.004) | 0.529 | 0.214 | −0.001 (−0.003 to 0.000) | 0.497 | 0.378 | No |
| Ploidy | +0.020 (−0.018 to 0.058) | n/a | 0.005 | 0.000 (−0.004 to 0.003) | n/a | 0.030 | n/a |

†: control drugs

#### 3.9.2 Individual SNPs

The individual-SNP model did worse than tissue alone (Table 8). In PRISM, it lowered both correlations in every fold, significantly so across all drugs (Holm p = 0.019). In the 630 independent GDSC lines, it lowered both in all 25 folds (Holm p < 0.001 across all drugs and p = 0.004 on the control drugs). The selection step did find the known *NQO1* effect. Among about 715,000 SNPs, rs1800566 ranked 3rd, 17th and 36th for 17-AAG in the three PRISM folds in which 17-AAG was a training compound, and was among the top 10 in 20 of the 25 GDSC folds (median rank 6). Prediction for 17-AAG improved by 0.108 (−0.084 to 0.300) in PRISM and by 0.007 (−0.046 to 0.060) in GDSC, neither of which was significant. Selecting variants for each compound from the whole array therefore cost more accuracy than it gained, even when a strong variant was found. Because the size and significance criteria were not met, the shuffle test was not run.

**Table 8.**
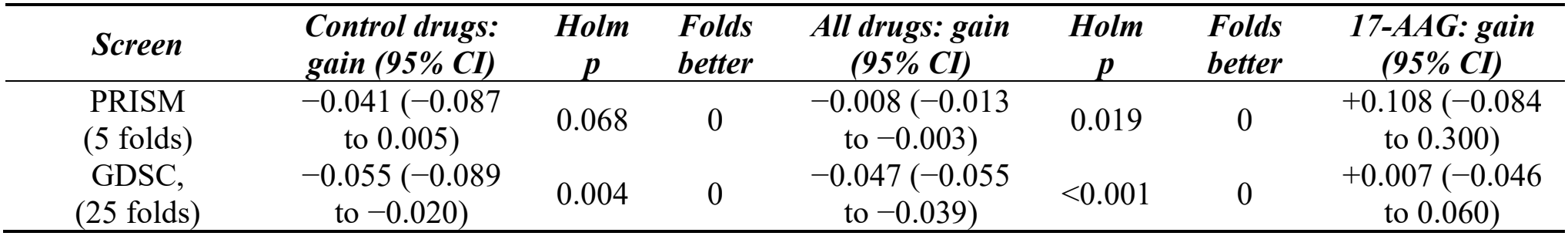
Gain of the individual-SNP model over the tissue-only ridge model on unseen lines (exploratory), with 95% confidence intervals. Holm p-values cover the two main measures. 17-AAG was scored only in folds in which it was a training compound (3 of 5 in PRISM).

#### 3.9.3 *NQO1* in PRISM

In PRISM, the loss-of-function allele of rs1800566 was associated with resistance to tanespimycin at the four doses from 0.01 to 0.6 µM (0.38 to 0.94 LFC per allele; two-sided p from 4.4 × 10^−12^ to 7.5 × 10^−6^; 320 to 338 lines). At 2.5 µM, the dose named in advance, the effect was smaller, +0.21 (−0.01 to 0.43), and not significant in a two-sided test (p = 0.060; p = 0.040 after also adjusting for each line’s general sensitivity). At that dose, the median LFC was −4.8, so nearly all lines were killed whatever their genotype. There was no effect at the two lowest doses. The association is therefore present in a second assay, although in largely the same cell lines.

#### 3.9.4 Chemistry and the SNP gain

No functional group showed a gain from the SNP embedding. Among the 44 groups with enough compounds on both sides, the smallest unadjusted p-value was 0.127, every adjusted p-value was at least 0.998, and the contrast in mean gain ranged from −0.005 to +0.003. Epoxide, which an earlier analysis in this project had reported as the group most dependent on genotype, gave −0.003 (p = 0.48). The single-variant test gave the opposite result (Table 9). Across the 16 quinones, the loss-of-function allele of rs1800566 was associated with resistance, by +0.073 LFC per allele against −0.007 for the other 1,426 compounds (difference +0.063, p = 0.0004). The difference held when the two ansamycins were removed, and again when the six anthracyclines were also removed, leaving eight compounds that include the established *NQO1* substrates menadione, mitomycin C and napabucasin. On those same quinones the pooled embedding gained nothing (−0.001, p = 0.88). The chemical class in which the named variant acts is therefore not a class in which the embedding helps.

**Table 9.** Association of rs1800566 (*NQO1*) with response to quinones as a class in PRISM (exploratory). The effect is the change in LFC for each loss-of-function allele, adjusted for tissue and averaged over compounds, where a positive value means resistance. p-values come from permuting compound labels within strata of potency and molecular size; the one-sided p-value is for resistance.

| ***Compounds*** | ***Doses*** | ***n*** | ***Quinones*** | ***Other compounds*** | ***Difference*** | ***p*** | ***One-sided p*** |
|---|---|---|---|---|---|---|---|
| All 1,442 | All doses | 16 | +0.073 | −0.007 | +0.063 | < 0.001 | < 0.001 |
| All 1,442 | ≥ 0.5 µM | 16 | +0.089 | +0.004 | +0.059 | 0.005 | 0.002 |
| Ansamycins removed | All doses | 14 | +0.025 | −0.007 | +0.018 | 0.052 | 0.026 |
| Ansamycins removed | ≥ 0.5 µM | 14 | +0.066 | +0.004 | +0.038 | 0.049 | 0.024 |
| Ansamycins and anthracyclines removed | All doses | 8 | +0.025 | −0.007 | +0.019 | 0.054 | 0.027 |
| Ansamycins and anthracyclines removed | ≥ 0.5 µM | 8 | +0.088 | +0.004 | +0.060 | 0.004 | 0.002 |

## 4. Discussion

### 4.1 Findings and interpretation

The main finding is negative but interpretable, and it was the same in two drug screens. With the same data, folds and tests, ridge regression detected the effect of known driver mutations and did not detect a gain from SNP features. This makes it less likely that misaligned data or a generally insensitive method explains the absence of an SNP gain.

The strength of the evidence differs between the two measures. Across all drugs, the confidence intervals for both SNP feature sets in ridge regression lie well below the required gain of 0.02, so a useful average improvement is unlikely with these representations. On the control drugs in PRISM, the interval for the SNP embedding extends to 0.071, above the required 0.05, so that screen alone could not exclude a useful gain. In the independent GDSC lines, the interval ends at 0.020, which makes a gain of 0.05 unlikely there as well. Repeating the PRISM analysis with four further divisions into folds lowered the upper limit in PRISM to 0.047.

In GDSC, both SNP feature sets outperformed shuffled genotypes without improving on tissue alone. The two screens differ in assay, response measure, drugs and cancer types, since GDSC includes blood cancers. Agreement across these differences makes it less likely that the result is specific to PRISM. The all-drug correlation of the tissue-only model was much higher in GDSC (0.297) than in PRISM (0.029), and the screens differ in too many respects for that contrast to be attributed to one cause.

Several explanations for the absence of a detectable SNP gain are compatible with these data, and the present study cannot distinguish among them. First, pooling removes variant identity. Averaging across 884,147 sites yields a vector dominated by heterozygosity, from which the signal of a single informative variant would be difficult to recover. This is the scale that published estimates imply. A genome-wide analysis of germline variants in 993 cell lines reported improved prediction for 12 of 265 drugs, a median of 44 variants retained for each drug, and mean effect sizes of 0.049 for significant germline associations against 0.125 for somatic ones on a one minus AUROC scale (12). An effect carried by a few tens of variants per compound would not be expected to survive a summary of the whole array. Pooling alone is not a sufficient explanation: an exploratory model that selected individual SNPs for each compound also failed to improve on tissue, and a screen of 63 functional groups identified no chemical class in which the embedding helped. Second, the input differs from natural DNA. The embedding was computed from array alleles concatenated end to end, so adjacent symbols do not correspond to adjacent bases in the genome. Heterozygous sites were encoded with the model’s own symbols, and two alternative encodings yielded the same verdict; however, the model was not pre-trained on sequences of this kind. The findings therefore apply to this particular use of the model rather than to SNP language models in general. Third, the sample size is small. About 208 training lines in PRISM and about 380 in the primary GDSC analysis are few for detecting common variants of small effect. At these sample sizes, the individual-SNP model, which selected among about 715,000 variants, lost accuracy relative to tissue alone. Finally, cell lines are a limited model of inherited drug response. Many pharmacogenomic variants act through drug metabolism and transport at the whole-organism level, processes that a viability assay in cancer cells does not capture.

The present result may appear to conflict with the report that germline variants contribute to drug sensitivity in cell lines (12). Both findings may hold, because the studies differ in three main respects. The present data cannot show which of them matters most.

First, average and single-drug effects differ. Menden et al. found a significant improvement for 12 of 265 drugs (about 5%), whereas the all-drug measure used here averages over every treatment, so that an effect confined to a few drugs would be largely diluted.

Second, the inputs differ. Menden et al. used individual variants (526,697 after filtering, with a median of 44 selected per drug), whereas the present SNP features summarize all sites in a single embedding or in 50 components. An exploratory model that selected variants for each compound did not improve on tissue here either; however, its selection method and response measures differed from theirs.

Third, the control drugs used here were chosen for somatic determinants. They test sensitivity to known mutations rather than to known inherited variants.

Sample size is a less likely explanation. Menden et al. analysed 993 lines, and the secondary GDSC analysis of 971 lines, which come from the same project, still showed no gain from the pooled SNP features.

This study therefore does not contradict the existence of germline effects on particular drugs. The strongest association reported by Menden et al., between *NQO1* and 17-AAG, was also present in the genotypes used here. A single variant can thus be associated with response to a particular drug while pooled representations of the whole SNP profile do not improve prediction on average. The association was also present in PRISM at doses below 2.5 µM. The individual-SNP model usually selected rs1800566 for 17-AAG but did not significantly improve prediction for that drug. The same allele was also associated with resistance to quinones as a class, the chemistry that *NQO1* acts on, whereas the pooled embedding gained nothing on those same compounds. A named variant paired with the chemistry it acts through is therefore detectable in these genotypes where a pooled representation of them is not.

Whether a different encoding or a germline cohort would reveal a signal remains to be tested.

### 4.2 Implications for evaluating drug-response models

Three design choices can change the apparent conclusion, in agreement with recent critiques of the field (13, 14). First, a mean by drug and dose should serve as the minimum baseline, since it reached a pooled correlation of 0.877 without any information about the cell line. The same baseline is high in the GDSC assay, where the published response has no dose axis: a mean by drug and screen reaches a pooled correlation of 0.85 on the logarithm of IC50 across 978 lines and 697 treatments, accounting for 73% of the variance, and grouping the folds by cell line does not change it. An earlier model of this kind on the same screen, combining genomic and chemical features, reported a coefficient of determination of 0.72 under 8-fold cross-validation and 0.64 on an independent blind test (5). A baseline that uses no information about the cell line therefore reaches a pooled agreement of the same order. The present calculation is exploratory and reproduces neither the features nor the folds of that study, so this is an indicative comparison and not a reproduction. Second, correlation should be measured within each drug and dose, because pooled measures mainly reflect differences between drugs and doses. Third, genotypes should be shuffled within tissue and models tested on unseen lines, as a comparison with a tissue-only model on known lines would have shown a large but misleading gain (Table 5). A positive control is equally important. Without the mutation result, the negative SNP finding could not be distinguished from an insensitive experiment.

### 4.3 Limitations

First, the positive control is limited in scope. Mutations passed with ridge regression only and on the control drugs only. The margin was narrow in PRISM (adjusted p = 0.048) and clear in GDSC (adjusted p < 0.001). Because the control drugs were chosen for their links to mutations, this measure favours mutations by design; it tests sensitivity rather than which type of feature is best overall.

Second, the neural model is not informative about SNPs. It did not pass the positive control, so its negative SNP results carry little weight. With the SNP embedding, it was worse than its tissue-only version on the control drugs (Table 3), which suggests that this model fits the embedding poorly rather than that the embedding is harmful.

Third, the decision rule was not fully independent of the PRISM data. It was set after small test runs, and the SNP-embedding part of the analysis was rerun twice after software errors. The GDSC plan was fixed before any real GDSC result was seen, but neither plan was registered externally.

Fourth, the confidence intervals are approximate. Those for PRISM are based on five folds, although four further divisions into folds gave the same verdict, and those for GDSC are based on 25 folds from five partitions of the same lines, which are not independent.

Fifth, the replication is independent in cell lines and drug assay, but not in genotype source. Genotypes for both screens came from the same COSMIC resource and mutations from the same DepMap release, so an error in either source would affect both. The neural model was not replicated, and gains smaller than the thresholds may have been missed.

Sixth, there is no SNP-specific positive control for the prediction models. The *NQO1* test shows that a known SNP effect is present in the GDSC genotypes, but it is a single-variant association test and does not show that the pooled models could detect an inherited effect of that size. In PRISM, the association was clear at intermediate doses but not significant at the dose named in advance, at which nearly all lines were killed. The individual-SNP model selected rs1800566 for 17-AAG but did not significantly improve prediction for that drug. The quinone class test extends the association from one compound to a chemical class, but it remains an association test, it rests on 16 compounds of mixed mechanism, and it says nothing about prediction.

Seventh, inherited and tumour-acquired variation cannot be separated in these genotypes.

Finally, the heterozygosity analysis, the comparison of encodings and the analyses in exploratory analyses were done after the main results were known. The first two describe what the embedding contains but do not show why it outperformed shuffled genotypes.

### 4.4 Future work

The individual-SNP model, which selected variants from the whole array for each compound, did not improve on tissue. Restricting candidates to known pharmacogenes or variants with established drug associations, such as rs1800566, may reduce the overfitting that arises when choosing among about 715,000 variants in a few hundred lines. The quinone result supports this approach: pairing one named variant with the chemistry it acts on gave a clear effect in the same cell lines. Inherited variation could be tested directly in a population cohort with prescription and outcome records, such as UK Biobank. Such a study would test a new hypothesis and need a power calculation, a positive control with a known genetic effect, and a baseline of clinical covariates and ancestry components alone. Attributing predictions to functional groups or variants is justified only if a genomic model first shows signal on unseen lines, a condition the current analysis code enforces.

## 5. Conclusion

In 346 cancer cell lines from PRISM, SNP features did not detectably improve the prediction of drug response beyond tissue, drug and dose, whereas known driver mutations did so for drugs that target their pathways. The same result was obtained in 630 independent cell lines from GDSC. The conclusion applies to pooled SNP representations in cell lines and rests on ridge regression; in an exploratory analysis, individual SNPs selected for each compound did not improve prediction either. It does not rule out effects of individual inherited variants on particular drugs (12), one of which was also observed in the GDSC lines. Two widely used evaluation choices produced an apparent genomic signal that did not generalize: on cell lines already present in training, a shuffled genotype vector reproduced the gain of the real one, and a mean by drug and dose reached a pooled correlation of 0.877 without any information about the cell line. On GDSC, that baseline accounted for 73% of the variance in the logarithm of IC50, close to the pooled figures published for genomic models of this kind. The contribution of this work is a controlled test of a widely attractive premise, together with evidence that commonly used evaluations can suggest a genomic signal where none generalizes.

## 6. Software, code and data

### 6.1 Software

The reported results were produced with Python 3.13.9, numpy 2.3.4, scipy 1.16.3, scikit-learn 1.8.0, rdkit 2026.03.2 and PyTorch 2.15.0.

### 6.2 Code

All analysis code is openly available at https://github.com/LinWZ-tw/chemsnp. The repository holds the scripts in src/, the result tables behind every table and figure in results/. The PRISM analysis is run end to end by run_all.ps1 and the GDSC replication by run_gdsc.ps1.

### 6.3 Data

No source data are redistributed with the code, because the licences of several sources do not permit it. The primary drug-response data are the PRISM Repurposing secondary screen, release 19Q4, from the DepMap portal at https://depmap.org. The replication uses the published fitted dose-response AUROC of GDSC release 8.5, October 2023, from https://www.cancerrxgene.org. The SNP-array genotypes are the complete genotypes of the COSMIC Cell Lines Project, which requires a registered account and whose licence does not permit redistribution. The somatic mutation matrices and the cell-line annotation are DepMap Public 24Q4. The two pretrained checkpoints, biomed.dna.snp.modernbert.113m.v1 and MoLFormer-XL-both-10pct, are on Hugging Face; the first was used with the tokenizer released alongside the checkpoint rather than the one bundled with the software library, for the reason given in Section 2.4.3. The derived matrices written by 01_prepare_data.py are large and are fully reproducible from these sources, so they are not deposited; the repository documents each one.

## 7. Use of artificial intelligence tools

Claude Code (Anthropic) assisted with coding, running the simulations and analyses, literature search and drafting of the text. The authors verified its output and are responsible for the content of the article.

